# Human neural activity reveals latent automatic value learning

**DOI:** 10.64898/2026.12.04.771376

**Authors:** Ido Ben-Artzi, Nathaniel D. Daw, Nitzan Censor, Franz Wurm, Nitzan Shahar

## Abstract

Humans have a remarkable capacity to use knowledge to guide their decisions, raising the question of whether the brain still learns from arbitrary experiences even when we know better. Here, we show that when obtaining a reward, the brain automatically assigns credit not only to action features that caused it but also to incidental features known to play no causal role. In a preregistered multisite study combining computational modeling with EEG recordings, we found concurrent encoding of relevant and irrelevant reward prediction errors. Crucially, irrelevant prediction errors were encoded even in participants whose choices were minimally influenced by irrelevant values. This dissociation between brain and behavior extends findings in nonhuman primates, suggesting that evolutionarily conserved learning mechanisms operate automatically even when conflicting with explicit knowledge.

## Introduction

Humans adapt their behavior by learning to associate actions with subsequent rewards (*1–4*). But which features of an action does reward reinforce? If you enjoy a piece of candy, does the positive experience strengthen only your preference for the flavor you chose, or does it also make you more likely to use the same hand the next time you reach for candy? Recent work shows that even when people explicitly know that an action feature has no influence on the outcome, they still automatically associate it with reward, leading to suboptimal choices and reduced monetary gains (*5–13*). These results suggest parallel value representations guide human choice, one which follows participants’ knowledge and one which does not. Interestingly, substantial individual differences have been observed, such that the choices of a considerable proportion of participants were minimally influenced by such *outcome-irrelevant learning* (*5*, *6*, *14*). However, because prior studies relied exclusively on choice behavior, they could not separate covert outcome-irrelevant value learning from its overt expression in decision. When choices are unaffected by irrelevant features, does the brain genuinely restrict value updating to relevant features, or does it still compute outcome-irrelevant values while preventing them from guiding behavior? Resolving this fundamental question requires measuring neural value-updating signals at the moment of outcome delivery, independent of the influence of these values on choice. Here, in a preregistered multisite international collaboration, we combined computational modeling with trial-by-trial electroencephalography (EEG) encoding analyses time-locked to reward feedback. By tracking neural reward prediction error signals, we test whether the human brain automatically computes value updates for outcome-irrelevant action features even when those learned values are not expressed in choice behavior.

Reinforcement learning processes are supported by the brain’s dopaminergic system (*15–17*). Specifically, it has been shown that phasic dopamine activity encodes a prediction error (*3*). Yet, recently, it has been suggested that dopamine encodes not one, but multiple feature-specific reward prediction errors, such that the obtained reward is compared to the value previously associated with each feature of an action (*18–21*). Empirical support for feature-specific reward prediction errors has come from neural recordings in nonhuman primates (*21*). The monkeys selected between two stimuli that differed along three features: color, location, and motion. Importantly, the only outcome-relevant feature was the stimulus’ color (e.g., choosing red yields water with 100% probability, whereas choosing green yields no water). In contrast, location (left vs. right) and motion (up vs. down) were outcome-irrelevant features, but remained relevant for performing the task by guiding spatial attention and the required saccadic response. Macaques were trained on the task and reliably based their choices on color alone. Nevertheless, neurons across multiple brain regions (i.e., caudate nucleus, ventral striatum, dorsolateral prefrontal cortex, and anterior cingulate cortex) redundantly encoded reward prediction errors specific to the outcome-irrelevant location and motion features. This suggests that even when behavior is guided solely by the outcome-relevant feature, the macaque brain continues to monitor the association between reward and outcome-irrelevant features.

Unlike other primates, humans can be verbally instructed about the environment in which they are acting. For instance, instructions can specify which options are preferable or provide knowledge about which features should drive choices (*22–25*). In human cognitive experiments, instructions assist participants in forming a causal model of the task, for example by telling them which features are relevant to the outcome and which are not (*23*, *25–27*). Surprisingly, studies have suggested that the influence of instructions on neural credit assignment processes might be more limited than previously thought. In a notable study, participants performed a reinforcement learning task while their neural activity was recorded using EEG (*28*). Critically, they were informed in advance of each stimulus’s true reward probability, thus eliminating any need to learn these contingencies through experience. Neural activity nonetheless showed that the brain continues to learn from feedback even when reward contingencies are already known. Furthermore, recent behavioral studies have shown that instructions alone are not sufficient to restrict choice behavior to outcome-relevant features. Instead, value learning for outcome-irrelevant features continues to influence choices across motor and visual domains, practice, and monetary stakes (*6*, *8*).

While the effects of outcome-irrelevant information on choice behavior are consistently observed at the group level, there are substantial individual differences such that the choices of some individuals are minimally influenced by such arbitrary associations (*5*, *29*). This raises a fundamental question: are outcome-irrelevant reward prediction errors encoded even in the neural activity of individuals whose choice behavior is minimally influenced by outcome-irrelevant values? This question is what motivated our current preregistered investigation, where we use neural data to infer whether outcome-irrelevant values are redundantly learned, even when they are not affecting choice behavior. For that purpose, 76 participants across two sites (Tel-Aviv: N=40, Leiden: N=36) completed a reinforcement learning task while their neural activity was recorded using EEG. Importantly, participants were instructed that stimuli in the task (i.e., cards) predicted reward, whereas their randomly assigned location on the screen (i.e., left or right) was outcome-irrelevant. Across both sites, outcome-irrelevant reward prediction errors were consistently encoded in neural activity immediately after participants saw how many points they had won for their current choice. This suggests that the human neural system computes feature-specific prediction errors, even for features known to be outcome-irrelevant. Crucially, outcome-irrelevant reward prediction errors were also encoded in the neural activity of participants whose behavioral choices were not influenced by learned location values. Thus, we conclude that the human brain redundantly learns the value of action features known to be outcome-irrelevant, even when their influence on choice is inhibited. Remarkably, this latent learning persists even when explicit instructions guide humans to the optimal structure of the environment, and despite these arbitrary associations holding no prospect of informing future choices.

## Results

Seventy-six individuals (Tel Aviv: N = 40; Leiden: N = 36) played a reinforcement learning task while their neural activity was recorded using EEG (see Fig. 1A). The task was designed to test whether outcome-irrelevant locations are assigned credit despite explicit knowledge that they do not influence reward. The task included four shape cards (circle, square, triangle, and star), and on each trial the computer randomly offered two of the four cards to participants to choose from. Participants then chose one of the two offered shape cards in an attempt to maximize their monetary bonus (i.e., winning 10€). Importantly, the cards’ locations on the screen, namely whether a card appeared on the left or right, were randomly assigned and thus unrelated to outcomes. Participants were explicitly instructed on this fact and quizzed on their understanding that card identity alone determined reward, whereas card location did not (see Supplementary Note 1 for the full transcript). Following each choice, participants received feedback indicating the number of points won on that trial (1 to 99 points). Reward magnitude depended solely on the identity of the chosen card. Each card’s current expected value slowly fluctuated over time according to a random walk to keep participants learning across the 400 trials (see Methods and Fig. 1B).

**Fig. 1.**
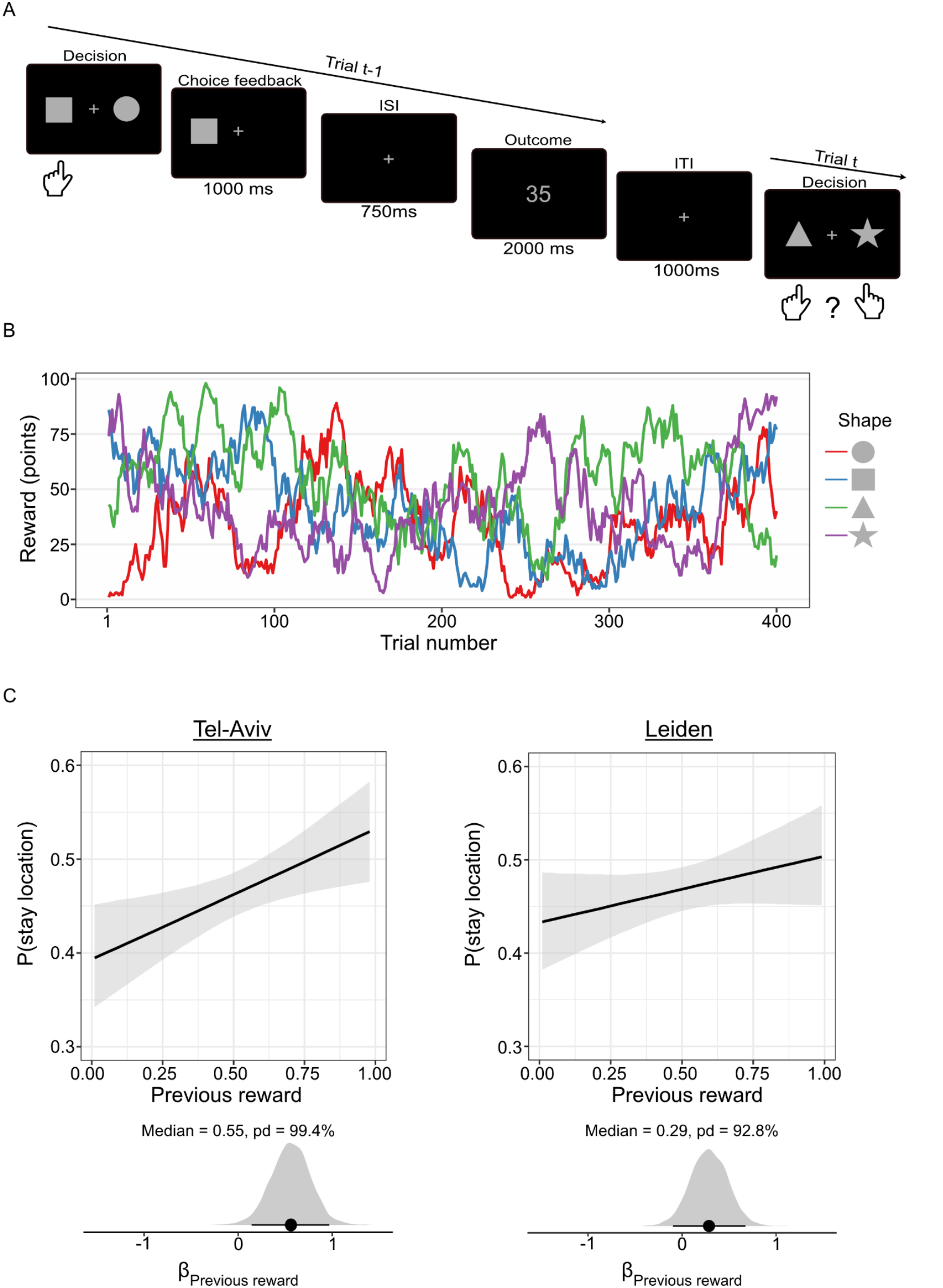
Task design and behavioral signature of outcome-irrelevant learning. 76 participants at two sites (Tel Aviv: N = 40; Leiden: N = 36) played a card game while their neural activity was recorded using EEG. **(A)** The task included a total of four shape cards (circle, square, triangle, and star), and in each trial, participants chose one of the two offered shape cards and received feedback indicating the number of points won on that trial (1 to 99 points). **(B)** Participants were explicitly instructed and quizzed on their understanding that reward magnitude depended solely on the identity of the chosen card, and that the cards’ locations on the screen, namely whether a card appeared on the left or right, were randomly assigned and thus unrelated to outcomes. To keep participants learning across 400 trials, the expected value of each card slowly fluctuated over time. Participants were highly adept at learning the cards’ underlying expected values (see Supplementary Note 2). **(C)** Across both sites, we replicate previous behavioral findings showing that choices are determined by arbitrary associations between reward and outcome-irrelevant locations. Specifically, when in trial *t,* two different cards from trial *t-1* were offered (see Panel A), participants were more likely to repeat their previous location selection the more points they got for their previous choice. The upper part depicts the regression line with the 95% HDI in the shaded area; reward values from 1 to 99 points were divided by 100 to rescale them to a 0.01 to 0.99 range. The lower part of the panel depicts the Bayesian posterior for the effect of the previous reward on location choice. The black circle depicts the posterior median, and the horizontal line depicts the 95% HDI.

### Human choices are affected by outcome-irrelevant values

#### Computational modeling

As expected, participants were highly capable of tracking the fluctuating reward value of each card (see Supplementary Note 2). Importantly, to examine whether participants assign credit from the outcome also to the outcome-irrelevant chosen location, we fitted a hierarchical Bayesian computational model to choice behavior (see Methods for a full description of the model). We applied a Rescorla-Wagner reinforcement learning model in which rewards update the values of both the chosen card and the chosen location (*18*, *20*, *30*). On each trial, each feature value was updated using a feature-specific prediction error that compared the obtained reward with the expected reward previously associated with that option. The model includes two separate decision-weight free parameters, w_card_ and w_location_, which capture for each participant the influence of outcome-relevant card values and outcome-irrelevant location values on choice, respectively (*8*). In addition, we model separate perseveration/switching parameters for both features (⍴_card_ and ⍴_location_), capturing tendencies to repeat (when ⍴ is positive) or switch (when ⍴ is negative) cards/locations irrespective of the outcome. This framework thus disentangles decision processes driven by outcome-irrelevant learning from those driven by outcome-relevant learning and reward-independent choice tendencies. Replicating previous behavioral results, we found at both sites that the model in which outcome-irrelevant location values affect choice better predicts participants’ behavior when compared to a model where location values are assumed to not impact decisions (see Supplementary Note 3).

#### Model-independent behavioral marker of outcome-irrelevant learning

Following best practice guidelines for computational modeling of choice behavior, we derived a model-independent marker and tested its presence in empirical data (*31*, *32*). The behavioral marker focuses on trials in which the two cards offered on the current trial (*t*) differ from those offered on the previous trial (*t-1*) (see Fig. 1A). Because choices should depend solely on the identities of the currently offered cards, the number of points earned on trial *t-1* should theoretically not influence the current decision. However, if credit is also assigned to the previously chosen location, receiving more points at the previous trial should increase the tendency to choose that same location again, regardless of the card presented there. To test this, we fitted a hierarchical Bayesian logistic regression predicting whether participants repeated (on trial *t*) the location chosen on the previous trial (trial *t-1*) as a function of the number of points received on the previous trial (trial *t-1*). Across both sites, we found that receiving more points on the previous trial increased the probability of repeating the previously chosen location on the current trial, thus replicating previous behavioral results (Tel Aviv: posterior median = 0.55, Highest Density Interval (HDI) 95% [0.13, 0.95], pd = 99.4%; Leiden: posterior median = 0.29, HDI95% [-0.09, 0.68], pd = 92.8%; see Fig. 1C).

### Humans show a neural signature for outcome-irrelevant prediction-error coding

If participants indeed learn values for the spatial locations based on obtained rewards, these outcome-irrelevant values should be reflected in neural activity. We therefore estimated the trial-by-trial feature-specific prediction errors from the computational model and examined whether neural activity during outcome presentation encoded a location-specific prediction error (i.e., the difference between the obtained outcome and an expectation derived from the recent reward history of the chosen location). Specifically, we fitted a multiple linear regression at each time point and electrode predicting the amplitude of the EEG signal in the 1000 milliseconds (ms) following outcome presentation by the trial-by-trial prediction errors (i.e., signed PE) [i.e., EEG∼β(PE_card_)·PE_card_+β(PE_location_)·PE_location_]. We used a cluster-based permutation analysis (see Methods) to search for clusters of neighboring electrodes and consecutive timesteps where the model coefficients β(PE_card_) and β(PE_location_) were significantly different than zero. As expected from previous literature (*33*, *34*), we found in both sites a significant cluster encoding outcome-relevant prediction errors (i.e., β(PE_card_): Tel Aviv: 60ms to 565ms, p=0.002; Leiden: 160ms to 995ms, p<0.001; see Fig. 2A; note that cluster time edges are not estimates of when the effect begins or ends (*35*)). Extending previous work, we also found at both sites a significant cluster encoding outcome-irrelevant prediction errors, which, to our knowledge, has not previously been demonstrated in humans [i.e., β(PE_location_): Tel Aviv: 450ms to 790ms, p=0.038; Leiden: 445ms to 935ms, p=0.004; see Fig. 2B] (see Supplementary Note 4 for results for the combined dataset). Notably, in both sites, the relevant and irrelevant prediction-error clusters displayed opposite associations with EEG activity (see Fig. 2). To ensure that the effect is not driven by a statistical artifact due to the strong association of the two PEs (Pearson’s r=.55, as both PEs are determined by the same reward), we fitted an additional reparameterized model where EEG is instead predicted by the reward and the two feature-specific Q-values of the chosen option, and found the same effects [i.e., EEG∼β(Reward)·Reward+β(Q_card_)·Q_card_+β(Q_location_)·Q_location_; see Supplementary Note 5]. Thus, we conclude that the human brain calculates feature-specific prediction errors, even for features explicitly known to be outcome-irrelevant.

**Fig. 2.**
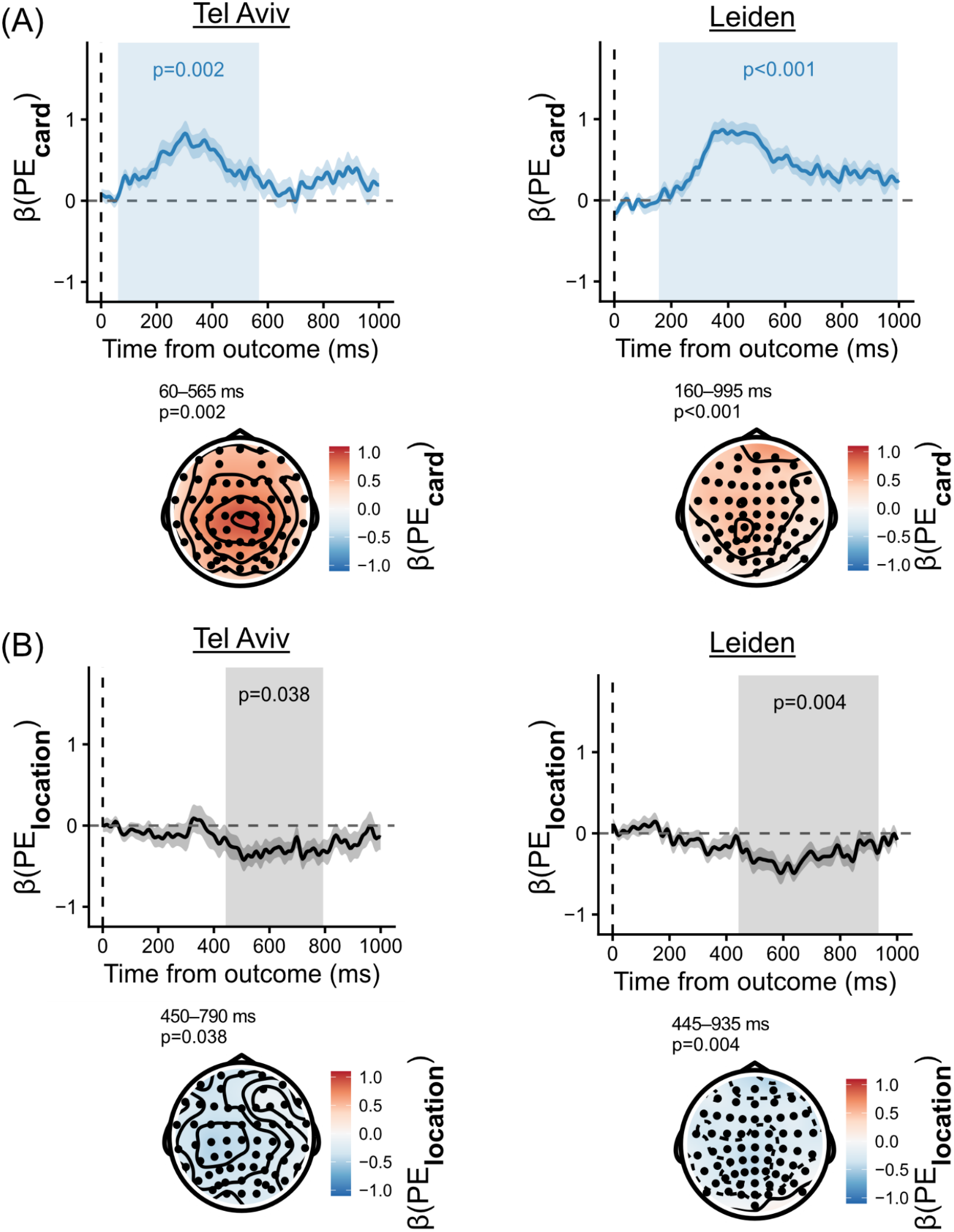
Feature-specific reward prediction errors are encoded in neural activity. We used the computational model to estimate, from choice behavior and obtained rewards, trial-by-trial prediction errors for each feature, and then tested whether these estimates predicted the EEG signal amplitude following outcome presentation. **(A)** As expected from previous literature, we found encoding of outcome-relevant prediction errors [i.e., β(PE_card_)] in both Tel Aviv (left) and Leiden (right). **(B)** Notably, we also found encoding of outcome-irrelevant prediction errors [i.e., β(PE_location_)] in both Tel Aviv (left) and Leiden (right). The upper part of each panel depicts the average regression coefficient across all electrodes, with time points within the significant cluster shadowed by the colored rectangle. The lower part depicts the scalp topography, with colors showing the average regression weight for each scalp electrode over the time course of the significant cluster.

### Neural activity reflects the interaction between feature-specific prediction errors

A key implication of a feature-specific prediction-error model is that value updates are driven by two separate quantities, rather than by a weighted average net prediction error (*20*). The use of continuous outcomes in the current design allowed us to distinguish between these two prediction errors because, unlike with binary outcomes, they frequently had a different sign, reflecting oppositely valenced value updates. We defined congruent trials as cases in which both prediction errors were positive or negative (73% of trials), whereas on incongruent trials, one value update was positive and the other was negative (27% of trials). We hypothesized that if value updating processes differ depending on the congruency of the two reward prediction errors, this should be reflected in neural activity. We thus extended the regression model described above to include the interaction between the two prediction errors, which is positive in congruent and negative in incongruent trials (i.e., the regression model was extended to be: EEG∼β(PE_card_)·PE_card_+β(PE_location_)·PE_location_+β(PE_card_xPE_location_)·PE_card_xPE_location_). Across both sites, results show strong evidence that the interaction between the two prediction errors (i.e., PE_card_xPE_location_) was encoded in the EEG signal (Tel Aviv: 165 ms to 995 ms, p < 0.001; Leiden: 425 ms to 920 ms, p<0.001; see Fig. 3) (see Supplementary Note 6 for results in the combined dataset). This indicates that the congruency between feature-specific prediction errors is reflected in neural activity following the receipt of reward, with the neural response differing depending on whether the two value updates have the same or opposite signs.

**Fig. 3.**
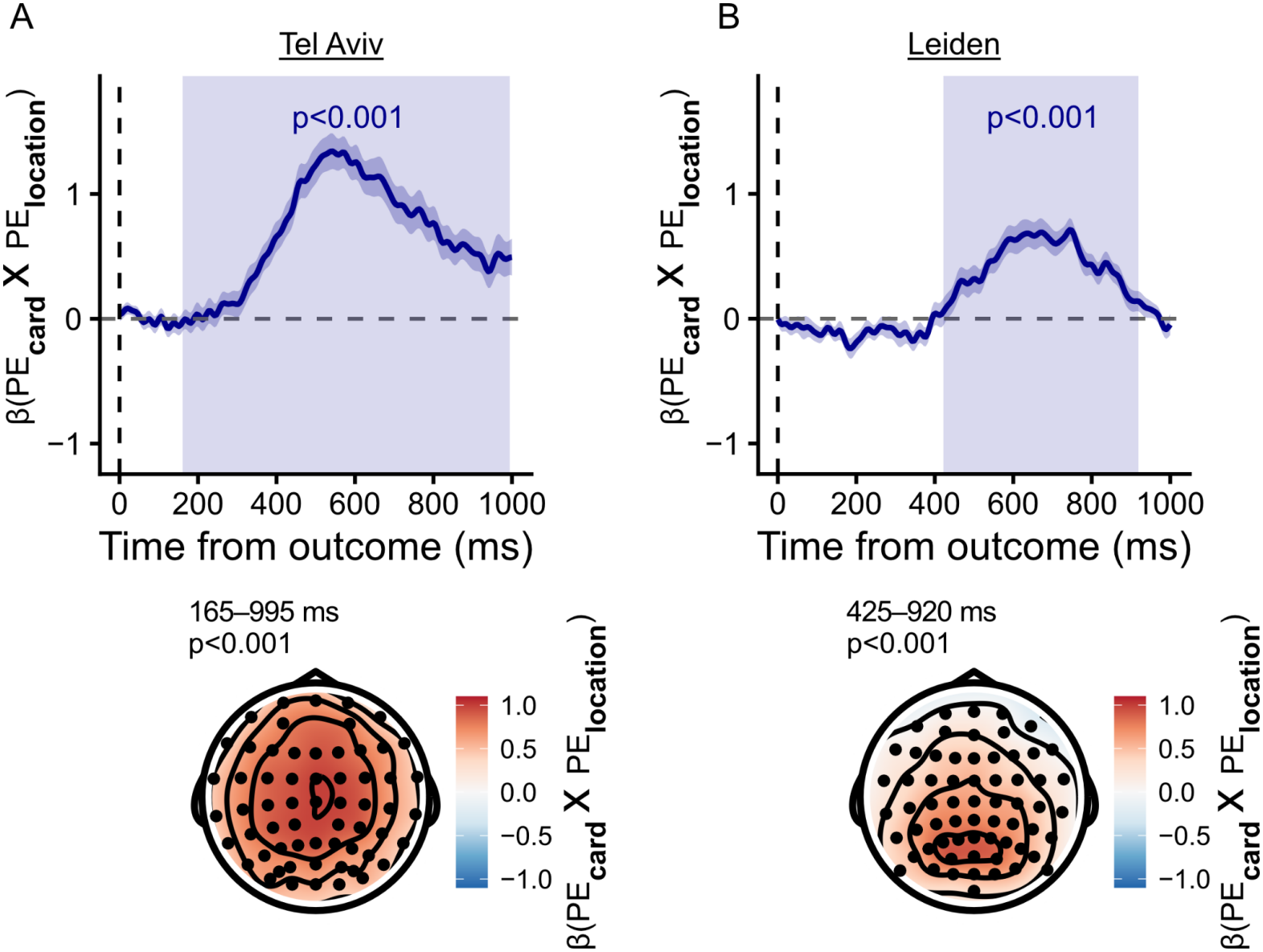
The congruency between feature-specific reward prediction errors is reflected in EEG activity. We designed the task to include continuous outcomes, leading to trials with congruent (i.e., where prediction errors share the same sign) or incongruent value updates (i.e., where prediction errors lead to opposite value updates). To test whether this congruency between reward prediction errors is reflected in neural activity, we extended the previously reported regression analysis to include also the interaction between the two prediction errors (i.e., we estimated β(PE_card_xPE_location_)). In both sites (**A -** Tel Aviv, **B** - Leiden), we found a significant cluster indicating that the interaction between prediction errors is encoded in neural activity. The upper part of each panel depicts the average regression coefficient across all electrodes, with time points within the significant cluster shadowed by the colored rectangle. The lower part depicts the scalp topography, with colors showing the average regression weight for each electrode over the time course of the significant cluster.

### The human brain learns outcome-irrelevant values even when they are not used for choice

Interestingly, there are substantial individual differences in the degree to which outcome-irrelevant values affect choice, with some participants showing minimal behavioral effects, as captured by the w_location_ parameter (see Fig. 4A and the computational modeling section). This raises the question of whether participants who show little or no behavioral effect do not learn arbitrary associations between location and reward in the first place, or whether the associations are formed automatically and tracked by the brain, but their influence on choice is subsequently inhibited during choice deliberation. These two hypotheses cannot be distinguished based on behavioral data alone. However, finding that outcome-irrelevant values are encoded in the neural activity of participants who show no corresponding behavioral effect would provide strong support for the second hypothesis. To test this, we quantified the degree to which the PE_card_ x PE_location_ interaction was encoded in each participant’s EEG activity by averaging the effect across time points and electrodes within the significant cluster. We found that the EEG effect was consistent across participants such that 68 out of 76 participants had a positive average (89.5%; see y-axis in Fig. 4B). We then fitted a Bayesian linear regression predicting the individual EEG effect from the individual w_location_ parameter. We found that the EEG effect was consistent across different levels of the w_location_ parameter (slope posterior median = -0.38, HDI95% [-1.24, 0.45], pd = 81%; see Fig. 4B). Importantly, the predicted EEG encoding effect was substantially higher than zero even when the behavioral w_location_ parameter was equal to zero (intercept posterior median = 0.80, HDI95% [0.45, 1.14], pd = ∼100%; see Fig. 4B). This suggests that even participants whose choices were minimally influenced by outcome-irrelevant values latently learned these arbitrary associations.

**Fig. 4.**
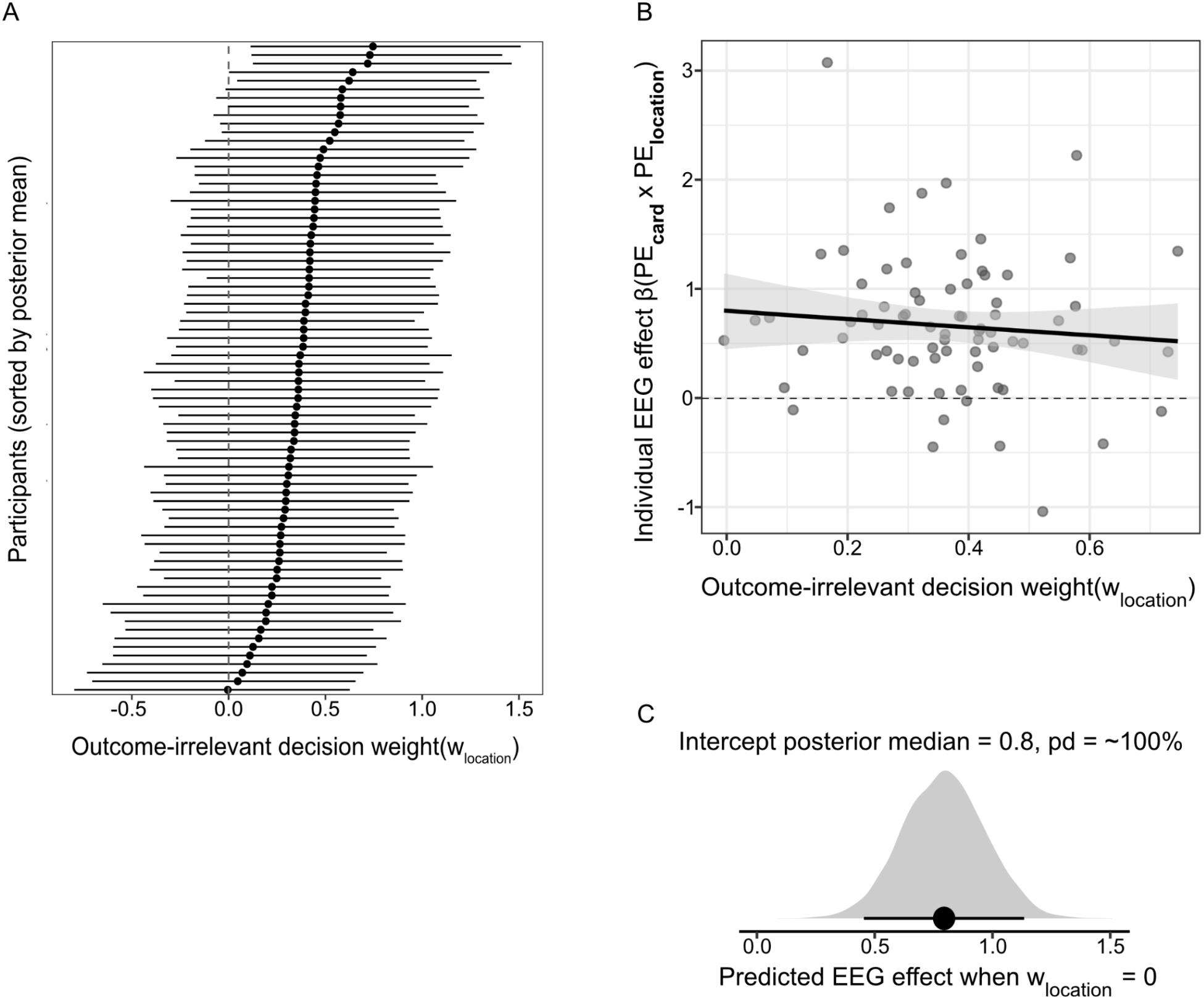
The brain encodes outcome-irrelevant values which are not used for choice. **(A)** We found substantial individual differences in the w_location_ parameter, such that some participants had minimal influence of outcome-irrelevant values on decisions. Rows represent individuals’ posterior estimates for w_location_, with the black circle showing the individual posterior mean, and the horizontal line the HDI95% for the participant’s parameter. **(B)** We fitted a Bayesian linear regression examining whether encoding of the interaction between feature-specific prediction errors in neural data is present even for participants whose decisions were minimally influenced by outcome-irrelevant locations. Each grey dot represents a participant, and the black line depicts the regression line with the 95% HDI in the grey shaded area. **(C)** We found that even when the behavioral w_location_ parameter is estimated as zero, the model predicts a substantial EEG encoding effect, as evidenced by the model’s intercept. The grey density represents the intercept parameter posterior, the black circle the posterior median, and the horizontal line the 95% HDI.

## Discussion

Humans possess a remarkable ability to use explicit mental models of their environment to focus on what matters for choice (*26*, *36*, *37*). Yet even when people hold explicit and accurate knowledge of a task’s causal structure, reward can automatically reinforce arbitrary, outcome-irrelevant aspects of an action, pulling human choices away from optimality (*11*, *29*). Because a substantial proportion of individuals show little to no trace of this bias in their overt decisions, behavioral measures alone cannot determine whether irrelevant action features are truly filtered out during learning or whether their values are covertly updated in the brain and subsequently blocked from guiding behavior. Here, in a preregistered multisite collaboration, we combined computational modeling of behavior with EEG recordings to directly track neural indicators of value updating. Across sites, we found a robust neural signature of outcome-irrelevant reward prediction errors immediately following reward delivery, demonstrating that the brain automatically compares obtained rewards against the expected value of irrelevant action features. Crucially, this neural encoding was reliably present even in participants whose overt choices were largely unaffected by these arbitrary associations. Together, these findings reveal a dissociation between value updating and behavioral control, showing that explicit knowledge of the world can govern what we choose without preventing the brain from automatically learning about the incidental features of those choices.

The automatic encoding of outcome-irrelevant values suggests that reward learning may draw on richer representations of experience than those specified by the task’s causal structure. Coming back to our previous example, an overly simplistic reinforcement learning account would assume that choosing to eat a caramel candy solely leads to an update of the value of choosing the caramel flavor based on the perceived taste (*4*). Yet the experience of eating the candy also includes features irrelevant to its taste, such as the hand used to pick it or the color of its wrapper (*26*). The Theory of Event Coding proposes that features of a stimulus, the action taken toward it, and its affective outcome are automatically bound together in an “event file” (*38–40*). Forming a detailed episodic representation of choice could lead the brain to form associations between reward and incidental features (*41–43*). Accordingly, it has been shown that reminding participants of irrelevant features of their previous choices biased their decision in line with the reward they previously obtained (*44*, *45*). In the current task, knowledge about outcome-irrelevance may thus have limited effect on the automatic binding of the chosen location and obtained reward into a unified episodic representation.

The observation that outcome-irrelevant values are encoded by the brain even when they do not influence choice challenges the idea that this learning is inherently maladaptive (*6*). Previous accounts of outcome-irrelevant learning were constrained by their reliance on observable behavior, thus understandably focusing on its detrimental impact on choice performance (*8*). However, in the current study, neural recordings allow us to characterize a latent value-learning process in which the brain encodes these associations but subsequently inhibits them from guiding choices. This suggests that previously reported individual differences may not reflect variance in outcome-irrelevant learning per se, but rather variance in how effectively individuals prevent these automatically learned values from biasing their behavior (*5*, *6*, *46*). Crucially, while the influence of outcome-irrelevant values on decisions is suboptimal by design, solely learning these values latently without having them affect behavior is not inherently detrimental.

It has been shown that individuals monitor the adequacy of their value representations when feature relevance is not explicitly indicated (*26*, *47–49*) or when instructed contingencies are false (*23*, *50*). Specifically, it has been suggested that the brain acts as a “mixture of experts” system, whereby the reliability of each feature in predicting reward is continuously examined, guiding a rational allocation of control over behavior (*51–53*). Notable evidence for this theoretical account comes from an EEG study in which human participants made two actions within each trial and then had to infer which of two subsequent outcomes should be assigned to each action. Neural activity reflected both candidate solutions to this credit assignment problem, as well as an arbitration process that determined which solution should guide behavior (*54*). Crucially, our results indicate that this evaluative process may persist even in the presence of established knowledge, raising the question of why the brain continues to evaluate features that are already known to be irrelevant to outcomes.

One possibility supported by the literature is that these associations help learners adapt when the environment unexpectedly changes (*6*, *21*). In a recent experiment, participants were asked to associate rewards with two-feature stimuli (i.e., category and color) while being explicitly told which of the two features they would have to base their future decisions on (*55*). When later unexpectedly asked to decide based on the feature instructed as irrelevant, they were nevertheless able to recall its association with reward. This suggests that their memories retained more detail than the task required, allowing them to adapt to the unexpected decision trials about the irrelevant feature. Given that learners in natural environments are rarely provided with a blueprint of the environment’s causal structure, and that explicitly instructed contingencies may be inaccurate or may change without notice, it may be adaptive for the brain to continue monitoring the external environment even when prior knowledge renders such evaluation unnecessary. This perspective is consistent with findings from perceptual decision making, where individuals remain sensitive to recent stimulus history even when stimuli are generated independently, and past observations therefore have no predictive value (*56*, *57*). It has been shown that such seemingly suboptimal sequential effects can arise from a near-optimal learning mechanism that assumes the environment may change over time (*58*, *59*). From an evolutionary perspective, the fact that brains evolved in volatile environments may have favored the retention of multiple value representations, which could potentially facilitate adaptation when previously irrelevant features become informative (*60*).

The maintenance of multiple value representations raises the question of whether their concurrent updates interact. Feature-specific reward prediction error models suggest that multiple value updating processes would occur following a single action, but how these concurrent updates may interact has received little attention (*19*, *20*). One potential source of interaction is whether the prediction errors agree in sign. For example, concurrent value updating may be driven either by prediction errors with the same sign or by a combination of positive and negative prediction errors. These two situations may be represented differently, as the underlying value updates are congruent in the first case and incongruent in the second. Our findings support this possibility by showing that the interaction between concurrent feature-specific prediction errors is reflected in the EEG signal. Such sensitivity to the sign of concurrent prediction errors is also compatible with a broader literature demonstrating computational and neural dissociations between positive and negative value updating (*61–66*). Future work could examine the theoretical underpinning of this effect and study whether the interplay between concurrent value updates is also reflected in subsequent behavior.

This work raises several interesting questions for future research. First, we found replicable evidence across both sites that EEG activity is differentially associated with outcome-relevant and outcome-irrelevant prediction errors. One notable difference concerns the polarity of these associations, with EEG activity showing a positive association with outcome-relevant prediction errors and a negative association with outcome-irrelevant prediction errors. A second difference concerns their temporal dynamics. The encoding of outcome-irrelevant prediction errors appeared to be delayed relative to that of outcome-relevant prediction errors, with the peak of the corresponding cluster shifting from approximately 300 ms to approximately 600 ms following outcome presentation. It remains to be seen whether these differences reflect distinct neural processes and whether they generalize when the relevance of the features is reversed, such that spatial location is outcome-relevant and stimulus identity is outcome-irrelevant. Second, in the current task, spatial location and the associated motor response were perfectly confounded, making it impossible to determine whether credit was assigned to the spatial location itself or to the motor response used to select it. Future studies should aim to dissociate these two components while accounting for the strong coupling between spatial locations and motor responses. Finally, the distinction between latent encoding of outcome-irrelevant values and their influence on choice offers a new perspective on previously reported associations with clinical phenotypes (*7*, *12*). A recent study has found that outcome-irrelevant values had less influence on decisions in adults with autism than in controls (*7*). The present findings make it particularly interesting to test whether individuals with autism latently learn outcome-irrelevant values at all. If indeed this learning supports adaptation to changing environments, reduced latent learning of these values could give us a hint about the mechanism underlying some of the challenges individuals with autism typically experience when circumstances change (*67*).

Overall, the current investigation uncovered a latent value learning process in humans, where reward associations are formed despite knowledge indicating their irrelevance. This speaks to longstanding debates about the similarities and differences between human and animal cognition (*68*), suggesting that humans’ remarkable capacity to form complex cognitive models of their environment coexists with evolutionarily conserved learning mechanisms that operate automatically and remain relatively insensitive to explicit knowledge.

## Acknowledgments

We thank Gabriela Ortiz Vargas, Amir Golan, Lior Raymond, Shir Davidovich, Liran Krupnik, Maya Oberhard and Danielle Catalogna for their instrumental contribution to data acquisition.

## Data availability

The behavioral data with model-estimated prediction errors and the outcome-locked EEG epochs from both sites are available on Zenodo (https://doi.org/10.5281/zenodo.24685238).

## Code availability

All preprocessing and analysis code is available at https://github.com/shahar-lab/Human-neural-activity-reveals-latent-automatic-value-learning.

## AI Usage statement

During the preparation of this work, OpenAI’s ChatGPT was used for language editing, and Anthropic’s Claude was used to review code and organize the accompanying GitHub repository. The authors take full responsibility for the accuracy and integrity of all content.

## Author Contributions Statement

Conceptualization: IBA, NS

Methodology: IBA, FW, NS

Investigation: IBA, FW, NS

Data curation: IBA, FW

Formal analysis: IBA

Funding acquisition: NS

Supervision: FW, NS

Writing - original draft: IBA

Writing - review & editing: IBA, ND, NC, FW, NS

