## Supplementary Material for "Human neural activity reveals latent automatic value learning"

Science
AAAS


### Supplementary Materials for

#### Human neural activity reveals latent automatic value learning


**Ido Ben-Artzi [1,2]*, Nathaniel D. Daw[3], Nitzan Censor[1,2], Franz Wurm[4†], Nitzan Shahar[1,2†]**

[1]School of Psychological Sciences, Tel Aviv University

[2]Sagol School of Neuroscience, Tel Aviv University

[3]Princeton Neuroscience Institute and Department of Psychology, Princeton University

[4]Health, Medical & Neuropsychology, Leiden University

*Corresponding author: ido.iba@gmail.com

†Co-senior authors


**The PDF file includes:**

**Materials and Methods**
**Supplementary Text**
**Figs. S1 to S5**
**References**

### Materials and Methods

#### Participants

EEG data were collected from 79 participants who were undergraduate students and participated in exchange for course credit. Participants were recruited from two sites, Tel Aviv University (N = 41, Mean age = 23.6, SD = 2.3, range 18 to 30; 27 female, 14 male) and Leiden University (N = 38, Mean age = 22, SD = 3.44, range 18 to 30; 34 female, 2 male, 2 non-binary). Inclusion criteria required participants to have normal or corrected-to-normal vision and report having no color blindness, psychiatric conditions, addiction to cannabis or alcohol, neurodevelopmental disorders, cognitive impairments, or history of head injury (see Supplementary Note 7). Exclusion criteria included pervasively inattentive task performance (1 Tel Aviv participant) or EEG data of insufficient quality for analysis (2 Leiden participants) (see Data Treatment section for specific details). The final sample thus comprised 76 eligible participants. The study was approved by Tel Aviv University's and Leiden University's Research Ethics Councils, and all participants gave informed consent prior to participation.

#### Measures

##### *Multi-armed Bandit Reinforcement Learning Task*

Participants played a “Casino Card Game” in which they were asked to select shape cards to maximize their monetary rewards while their neural activity was recorded using an EEG. The task included a set of four shape cards (square, triangle, circle, and star, each scaled to 80 x 80 pixels and presented in a uniform grey fill color; see Fig. 1A). On each trial, two of the four cards were randomly selected by the computer and offered to the participant. Cards were randomly assigned to the left or right side of the screen, and participants were asked to make a free card choice by pressing a corresponding response key ('s' for left, 'k' for right on a QWERTY keyboard; 6-second deadline in Tel Aviv and 2-second deadline in Leiden). After selection, the unchosen card disappeared, and the chosen card remained on the screen for 1000ms (choice feedback). Next, the chosen card disappeared as well, and a fixation cross appeared at the center of the screen for 750ms (inter-stimulus interval). Participants then received feedback indicating the number of points won on that trial (grey text appearing for 2 seconds in the middle of the screen showing a number between 1 and 99 points). The inter-trial interval was 1000 ms, during which a fixation cross was presented centrally (see Fig. 1A). The task consisted of four blocks with a hundred trials per block. After finishing every block, participants were given a short break.

Before starting the task, participants were instructed that their card choices directly influenced the number of points they won, and that the number of points each card yields would change throughout the task. Participants knew that achieving the highest number of points out of every 10 participants would make them earn a monetary bonus (10€ in Leiden or 40₪ in Tel Aviv). Participants were therefore encouraged to attend carefully to the outcomes associated with each card and to make choices aimed at maximizing their chances of obtaining the monetary bonus. Importantly, participants were instructed that the locations in which shapes are presented were random and had no influence on the number of points won. To confirm their understanding of the task, participants had to complete a 5-question quiz with 100% accuracy, including a specific question about the irrelevance of locations to outcomes. This ensured participants explicitly knew which task features were outcome-relevant/irrelevant before starting the task (see Supplementary Note 1 for instructions and quiz content).

Outcomes ranged between 1 and 99 points and depended on the chosen card. The payoff structure was generated through a random walk process in which each option's expected value changed gradually over time (*69*). Two sets of random walk expected values were generated and were randomly counterbalanced between participants. To generate the random walk sets, on the first trial, each card was given an initial value sampled uniformly between .01 and .99. Next, on every trial, the underlying mean payoff for each card was sampled from a beta distribution centered on the value from the previous trial, with the degree of variability determined by the parameter $\tau$ (Eq. 1). The actual reward observed on a given trial was then sampled from a second beta distribution, whose mode matched the current mean payoff but whose spread was governed by the parameter $\omega$ (Eq. 2). In this setup, $\tau$ dictates the long-term volatility of the random walk, while $\omega$ captures the short-term stochasticity surrounding the mean payoff for each single trial. We used a value of 4 for $\tau$ and 3 for $\omega$, generating two continuous random walk sets for all 400 trials in the RL task (see Fig. 1B).

$$[1] \quad \hat{r}_t \sim \text{Beta}\big(\alpha = 1 + \hat{r}_{t-1}e^{\tau},\ \beta = 1 + (1 - \hat{r}_{t-1})e^{\tau}\big)$$

$$[2] \quad r_t \sim \text{Beta}\big(\alpha = 1 + \hat{r}_t e^{\omega},\ \beta = 1 + (1 - \hat{r}_t)e^{\omega}\big)$$

##### ***EEG Recording***

At the Tel Aviv site, an ANT Neuro eego mylab system (ANT Neuro B.V., Hengelo, Netherlands) was used, with 64 wet Ag-AgCl EEG electrodes. All electrodes were placed according to the extended International 10-20 EEG system. The vertical EOG was monitored by an electrode placed below the left eye. Data were referenced online to the CPz electrode. An impedance of below 25 kΩ was sought for each electrode before starting the task. The obtained data had a sampling rate of 512 Hz.

At the Leiden site, a BIOSEMI Active-Two system (BioSemo, Amsterdam, The Netherlands) was used, with 64 wet Ag-AgCl electrodes placed according to the extended International 10-20 EEG system. Vertical and horizontal electrooculograms (EOG) were recorded from electrodes above and below the left eye and the outer canthi of both eyes, as well as the left and right mastoids. For online referencing and grounding, we used CMS (common mode sense) and DRL (driven right leg). An impedance below 25 kΩ was sought for each electrode before starting the task. Data were continuously recorded at a sampling rate of 512 Hz.

**Preprocessing.** We preprocessed the data using the EEGLAB toolbox (version 2024.2.1) implemented in MATLAB (*70*). First, we removed all EEG data recorded during breaks or on trials in which participants failed to respond in time. Second, the data were band-pass filtered between 0.5 and 35 Hz using the EEGLAB function pop_eegfiltnew with its default parameters (*71*). Third, the data were re-referenced to the average of the two mastoids (*54*). For two Tel Aviv participants with severe mastoid artifacts, the mastoid channels were removed, and the data were re-referenced to the average of all EEG channels. Independent component analysis (ICA) was performed using the extended Infomax algorithm as implemented in EEGLAB (runica) (*70*). Artifact-containing independent components (ICs) were identified using the ICLabel plug-in for EEGLAB (version 1.7) (*72*), which classifies ICs into seven categories (brain, muscle, eye, heart, line noise, channel noise, and other). Components were removed if the summed probability of the five artifact categories (muscle, eye, heart, line noise, and channel noise) exceeded 70% and the probability of being a brain component was below 20%. The ICA-cleaned continuous EEG was then segmented into epochs extending from 200 ms before to 1000 ms after outcome onset, and the EOG channel was removed. Finally, baseline correction was applied by subtracting the mean voltage in the -200 to 0 ms pre-outcome interval from all data points in the corresponding epoch, and analyses were made on data downsampled to 200 Hz.

##### ***Data Treatment***

Following our preregistered exclusion criteria, to account for inattentive responding in the reinforcement learning task, we removed trials with extremely fast (<300 ms; Tel-Aviv: 0.84% of trials; Leiden: 0.88%) or slow (>4000 ms; Tel-Aviv: 1.04%; Leiden: 0%) reaction times, as well as trials with no response (Tel-Aviv: 0.34%; Leiden: 0.97%). Participants whose trial omissions exceeded 20% of the total trials (Tel-Aviv: 0 participants, 0%; Leiden: 0 participants, 0%), or who repeated/switched response keys on consecutive trials in more than 70% of the trials (Tel-Aviv: 1 participant, 2.4%; Leiden: 0 participants, 0%), were excluded altogether from the analysis.

Bad EEG channels were detected based on kurtosis ($|z| > 5$), joint probability ($|z| > 5$), and spectral properties ($|z| > 3$) using the EEGLAB function pop_rejchan, and were interpolated using spherical spline interpolation. Epochs in which the amplitude on any channel exceeded ±300 μV were rejected. Two Leiden participants were excluded based on EEG data quality. One had a technical problem leading to all trials being rejected, and the other had a technical problem during recording that resulted in near-perfect correlations among all electrodes (i.e., electrode bridging). Including this participant did not change any of the results. This resulted in final samples of 40 (Tel-Aviv) and 36 (Leiden) participants. After behavioral and EEG trial rejection, out of 400 trials, an average of 387 trials per participant (SD = 15.3) entered the EEG analyses in the Tel-Aviv sample, and 372 trials (SD = 33.9) in the Leiden sample.

#### Procedure

Participants first completed an online demographic questionnaire, an exclusion criteria questionnaire, and a working memory capacity task and provided written informed consent (see Supplementary Note 8). Upon arriving at the lab, participants were first briefed on the study procedures. They were then seated in a dimly lit room prepared for EEG recording, where they completed the reinforcement learning task. In Tel Aviv, the reinforcement learning task was implemented in Python using the PsychoPy library (*73*), and in Leiden using the Expyriment package (*74*); data were stored on a network drive. Participants were debriefed about the study and were given course credit after completing the experiment.

#### Computational Model

To estimate trial-by-trial feature-specific prediction errors, we fitted behavioral data into a reinforcement learning computational model (*18*, *20*, *30*). The model maintains separate

Q-values for each feature. One set of Q-values represents the four outcome-relevant shapes, and another represents the two outcome-irrelevant locations. Following each trial, reward prediction errors are computed for each feature (i.e., $\text{PE}_{\text{card}}$ and $\text{PE}_{\text{location}}$) using a standard temporal-difference learning rule (Eqs. 3 and 4).

$$[3] \quad \text{PE}_{\text{card}} = \text{reward} - Q_{\text{chosen card}}$$

$$[4] \quad \text{PE}_{\text{location}} = \text{reward} - Q_{\text{chosen location}}$$

Feature-specific prediction errors are then used to update the corresponding Q-values according to a learning rate $\alpha$ (Eq. 5). That is, on each trial, the value of the chosen card (circle, square, triangle, or star) and the value of the chosen location (left or right) are both updated. Note that parameters are not recoverable in the current design when using two separate learning rates for the two features.

$$[5] \quad Q_{\text{f}} = Q_{\text{f}} + \alpha \cdot \delta_{\text{f}}$$

To predict choice, the model then combines the two feature values of each option (i.e., what card and on which location) based on the free parameters $w_{\text{card}}$ and $w_{\text{location}}$ (Eq. 6).

$$[6] \quad Q_{\text{net}} = w_{\text{card}} \cdot Q_{\text{card}} + w_{\text{location}} \cdot Q_{\text{location}}$$

In addition to reward-dependent value updating, the model includes a mechanism to account for reward-independent tendencies to repeat or switch previously selected features. This is implemented by updating E-values for each chosen feature according to a feature-specific parameter ($\rho_{\text{f}}$; Eq. 7). Positive values of $\rho$ reflect a bias toward repeating previously chosen options, whereas negative values capture a tendency to explore alternatives. E-values influence choice only on the next trial. E-values are tracked separately for the visual and spatial-motor domains, allowing the model to capture perseveration or switching tendencies within each modality.

$$[7] \quad E_f = E_f + \rho_f$$

Finally, the model combines Q-values and both E-values into a net value signal for each option. These signals are passed through a softmax function to produce the final choice probabilities (Eq. 8).

$$[8] \quad p(\text{choice}_i) = \frac{e^{Q_{\text{net } i} + E_{\text{card } i} + E_{\text{location } i}}}{\sum_j e^{Q_{\text{net } j} + E_{\text{card } j} + E_{\text{location } j}}}$$

#### Parameter recovery

Before fitting the model to empirical data, we confirmed the model's ability to recover true parameters from simulated behavior (*32*). For this purpose, we simulated 76 agents performing the task under the exact same conditions (400 trials, same random walk reward function).

Agents' parameters were sampled from a wide distribution [$\alpha \sim N(0, 1.5)$; $w_{card} \sim N(3,1.5)$; $w_{location} \sim N(0.5, 1.5)$; $\rho_{card} \sim N(0, 1.5)$; $\rho_{location} \sim N(0, 1.5)$]. $\alpha$ was logistically transformed to constrain it between 0 and 1. We observed strong recovery at both the population and individual levels, such that estimated parameters closely matched the true generative values and were highly correlated with the generative parameters ($r>0.79$; see fig. S1).

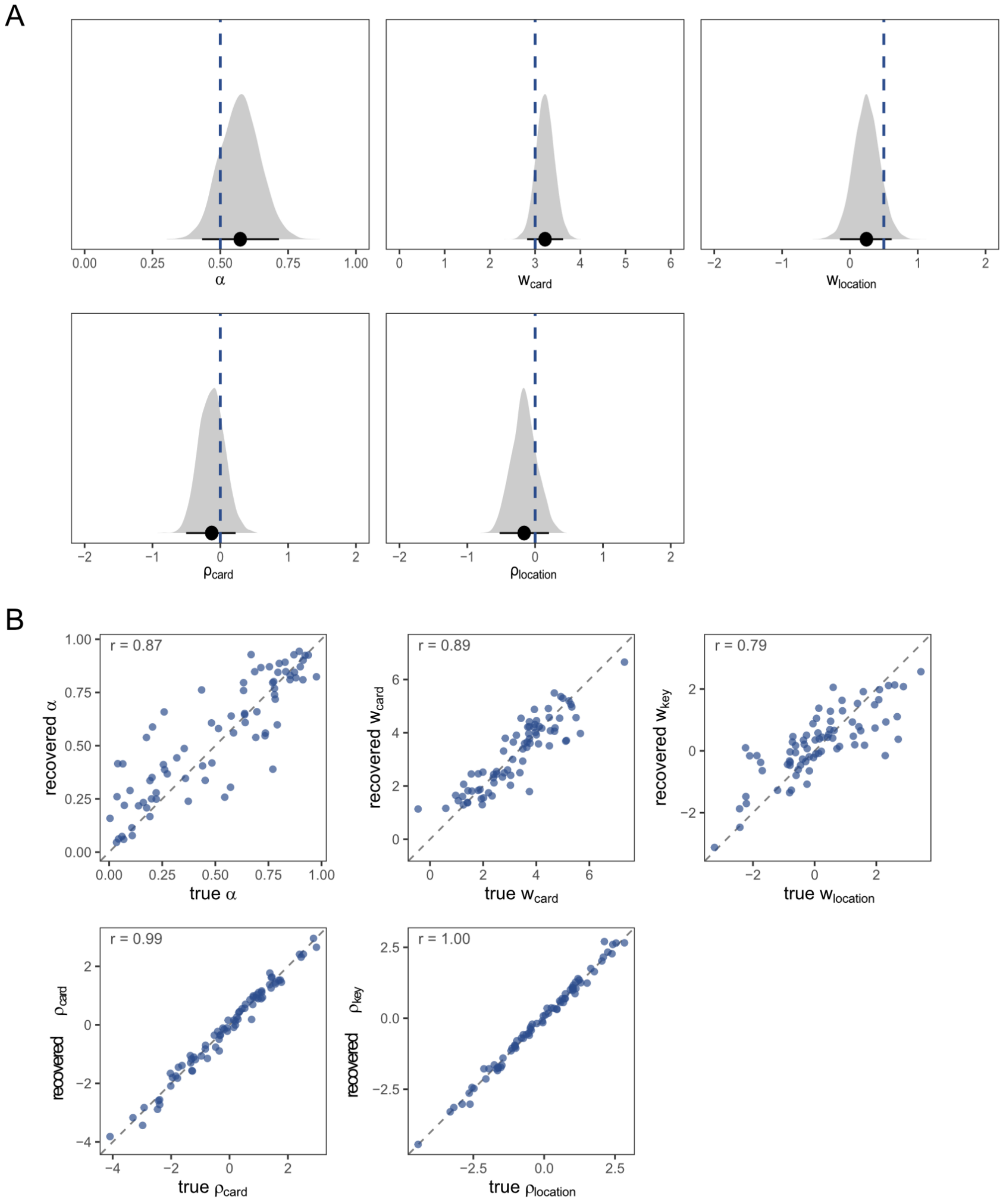



**Fig. S1. Parameter Recovery.** Before fitting the computational model to empirical data, we sought to verify its ability to recover simulated parameters. We found that parameters are recoverable at both the population-level (A) and the individual-level (B).

#### Bayesian parameter estimation

Bayesian hierarchical logistic regression and reinforcement learning computational modeling analyses were performed using the “brms” and “cmdstan” packages in R (*75, 76*). Using the computational model fit, we derived a trial-by-trial estimate for both reward prediction errors. Specifically, for each trial, we averaged the posterior samples of the two estimated prediction errors, providing us with a trial-by-trial estimate of the prediction errors experienced by each participant. Models included population-level parameters (fixed effects) and individual-level (random effects) parameters. Regression models were sampled with weakly informative priors $N\sim(0,1)$. In the computational model, population-level means had $N\sim(0,3)$ priors, population-level standard deviations had half-normal $N^{+}\sim(0,2)$ priors, and standardized participant-level deviations had $N\sim(0,1)$ priors. All chains were visually examined using trace plots, pair plots, and R-hat estimates to show good convergence. We report the median, HDI95%, and probability of direction for parameters' posterior distributions (for logistic regression, estimates are on the log-odds scale) (*77–79*). All models were fitted with 2000 warm-up and 2,000 samples per chain, each using four chains, allowing us to estimate uncertainty in both population-level and individual-level parameters.

#### Model-based single-trial EEG analysis

This analysis consisted of two steps. At the first level, single-trial regressions were fitted separately for each participant, electrode, and time point within the 0-1000ms post-outcome time window. In each regression, the EEG amplitude was predicted by the trial-wise card and location prediction errors ($PE_{card}$ and $PE_{location}$). In one of the analyses, their interaction ($PE_{card}$ x $PE_{location}$) was also included as a predictor. All predictors were z-scored within participants, and the PE interaction term was computed from multiplying the raw prediction errors and z-scored after multiplication. To account for between-participant differences in the overall scale of the EEG signal, each participant's regression weights (i.e., $\beta$) were divided by their standard deviation across all electrodes and time points (*54*), separately for each predictor, thus preventing participants with larger overall EEG amplitudes from dominating the group-level test. This scaling was used only for the group-level test. Time courses, topographies and individual effects (Fig. 4) show the unscaled regression weights.

At the second level, we used cluster-based permutation testing. The standardized weights were tested against zero at each electrode and time point using one-sample t-tests. Clusters were formed from adjacent time points and neighboring electrodes (within a 40 mm radius) (*80*) at which the uncorrected two-tailed p-value fell below 0.05, and the t-values shared the same sign. Cluster mass was defined as the sum of absolute t-values within a cluster. To obtain the null distribution for the permutation test, we randomly flipped the sign of each participant's full electrode x time map of regression weights 5000 times, and recorded the maximal absolute cluster mass across both signs in each permutation (*81*). Cluster p-values were computed as the proportion of permutations whose maximal cluster mass equaled or exceeded the observed cluster mass, controlling the family-wise error rate at $\alpha = 0.05$. The permutation test was performed separately for each predictor in each dataset.

#### Supplementary Note 1 - Instructions and Quiz

A PDF including the instructions and quiz can be downloaded using the following link: https://drive.google.com/file/d/1-ZWhyFh2aFv6N5XrA6MqJJsHkXoHasCw/view?usp=sharing

#### Supplementary Note 2 - Outcome-relevant learning

As expected, we found that participants were able to learn the fluctuating expected value of each of the four shape cards. Specifically, we fitted a hierarchical logistic regression and found across both sites that participants' accuracy (choosing the higher expected value option) was strongly associated with the difficulty of the trial (i.e., the absolute expected value difference between the options) (Tel Aviv: posterior median = 0.03, HDI95% [0.02,0.03], pd~=100%; Leiden: posterior median = 0.02, HDI95% [0.02, 0.03], pd~=100%). This indicates that participants successfully learned the latent expected values and tracked them throughout the experiment.

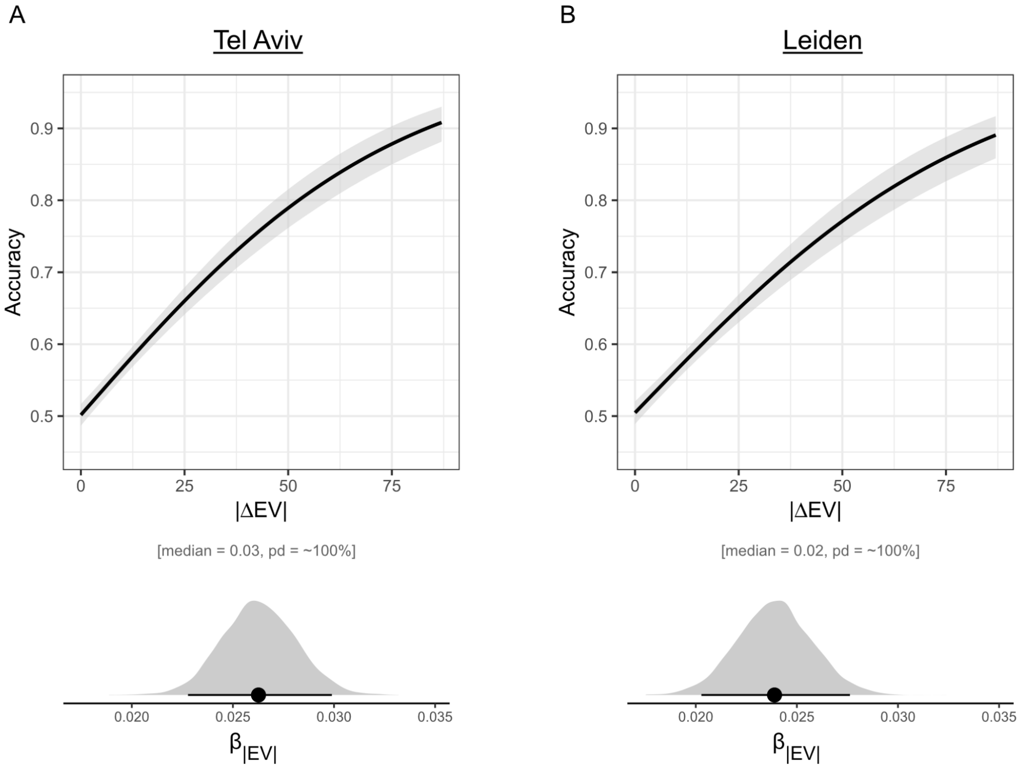


**Fig. S2. Participants learned the underlying expected values of each of the four shape cards.** Participants were required to choose cards by following action-outcome associations. The true expected value of each card slowly drifted across the task. We calculated, for each trial, which card had a higher true value, allowing us to code whether the participant was accurate in choosing the higher expected value card or not. We show that in both datasets (Panel A Tel Aviv; Panel B Leiden), participants were sensitive in their choices to the latent expected values of the cards. The upper panel shows the true underlying difference in the latent expected value of the two offered cards in a specific trial (x-axis) against the accuracy rate, showing that as the true expected value difference was higher, participants were much more likely to choose the better card. The lower panel shows the posterior distribution of the logistic regression, with the black circle representing the posterior median, and the black horizontal line the 95% HDI. Overall, this shows that participants were able to learn the expected values of the cards and track them with efficiency.

#### Supplementary Note 3 - Model comparison

To further assess whether participants' decisions were determined by outcome-irrelevant values, we conducted an empirical model comparison. Specifically, we compared the full model to a reduced model where $w_{location}$ is fixed to zero. We evaluated the models' out-of-sample predictive performance using expected log predictive density for held-out choices (elpd). Expected log predictive density, or elpd, was estimated at the trial level using Pareto smoothed importance sampling. For each model comparison, we used a normal approximation based on the elpd difference and its standard error to quantify the evidence that one model predicted the held-out data better than the other (*82–84*). We found that the full model predicted better in both datasets (Tel Aviv: $\Delta$elpd = 6.4, SE = 4.1; probability of better predictive accuracy = 94.2%; Leiden: $\Delta$elpd = 5.9, SE = 3.9; probability of better predictive accuracy = 93.6%), and thus was clearly better when looking at the combined dataset (Combined: $\Delta$elpd = 13.0, SE = 5.5; probability of better predictive accuracy = 99.1%).

#### Supplementary Note 4 - Encoding of feature-specific prediction errors in the combined dataset

When combining both datasets, we found a significant cluster for both outcome-relevant ($PE_{card}$: 145 to 995ms, $p<0.001$) and outcome-irrelevant ($PE_{location}$: 445 to 940 ms, $p=0.002$) prediction errors.

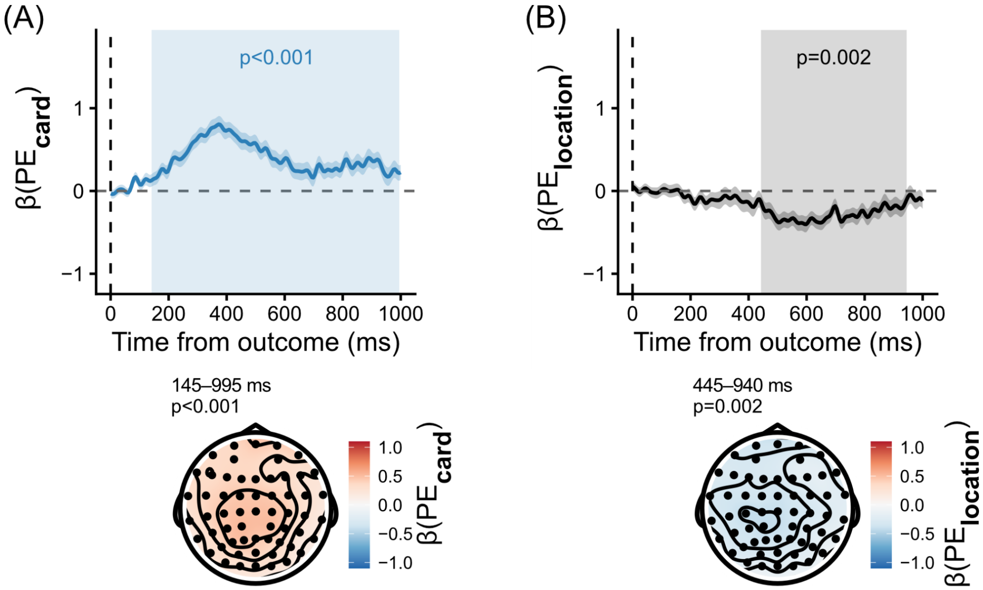


**Fig. S3**. **Encoding of prediction errors in the combined dataset.** We combined data from both Tel Aviv and Leiden to find encoding of both outcome-relevant and outcome-irrelevant prediction errors. The upper part of each panel depicts the average regression coefficient across all electrodes, with time points within the significant cluster shadowed by the colored rectangle. The lower part shows the average regression weight for each electrode over the time course of the significant cluster.

#### Supplementary Note 5 - Encoding of reward and feature-specific Q-values

To ensure that the encoding of $PE_{location}$ is not driven by a statistical artifact due to its strong association with $PE_{card}$, we fitted a reparameterized version of the same analysis (see Fig. 2), where EEG activity is predicted by the reward and the two feature-specific Q-values of the chosen option (i.e., $EEG \sim \beta_{Reward} \cdot Reward + \beta_{Qcard} \cdot Q_{card} + \beta_{Qlocation} \cdot Q_{location}$). Note that the only difference between the two parameterizations is that here reward is explicitly modeled rather than being treated as shared variance between the two prediction errors ($PE = reward - Q$) and thus not being accounted for by the model parameters. This reduced the collinearity of the predictors from .55 to .35. Nevertheless, results show a significant cluster for each of the three predictors, with the two Q-values showing opposite associations with EEG activity ($\beta_{Reward}$: 75ms to 620ms, $p<0.001$; $\beta_{Qcard}$: 135ms to 995ms, $p<0.001$; $\beta_{Qlocation}$: 315ms to 785ms, $p=0.007$).

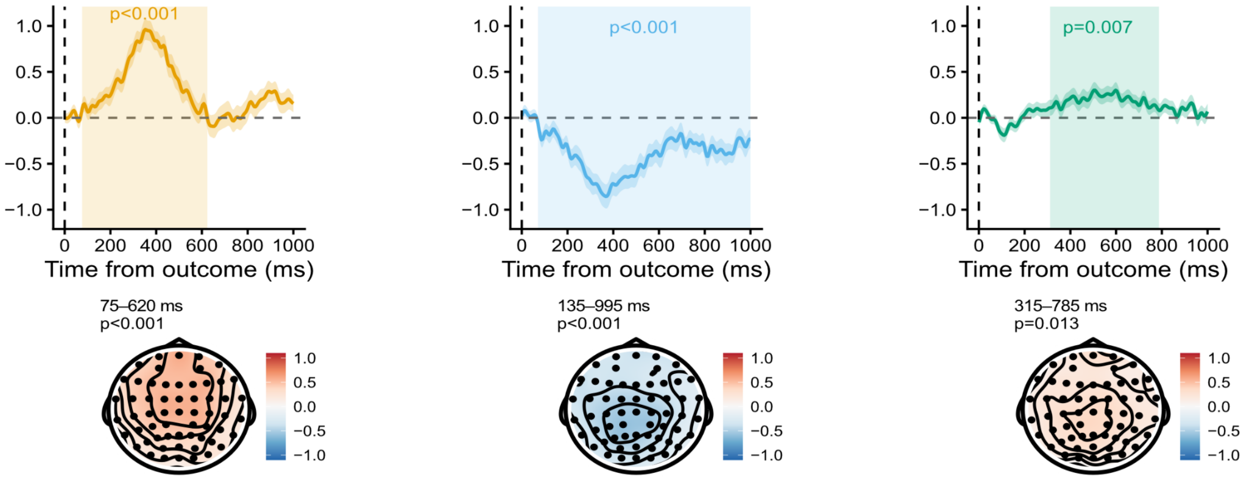


**Fig. S4. Reward and feature-specific Q-values are encoded in EEG activity.** We fitted a reparameterized regression model where EEG is predicted by reward and the two Q-values of the chosen option. Using the combined dataset, we found a significant cluster for each predictor. The upper part of each panel depicts the average regression coefficient across all electrodes, with time points within the significant cluster shadowed by the colored rectangle. The lower part shows the average regression weight for each electrode over the time course of the significant cluster.

### Supplementary Note 6 - Encoding of the interaction between feature-specific prediction errors in the combined dataset

When combining both datasets, we found a significant cluster for the interaction between outcome-relevant and outcome-irrelevant prediction errors ($\beta(PE_{card} \times PE_{location})$: 205 to 995 ms, $p<0.001$).

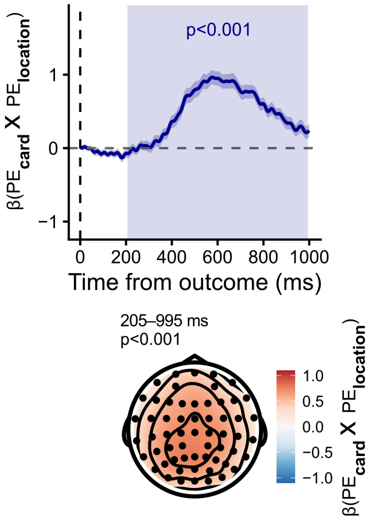



**Fig. S5.** We modeled the encoding of the interaction between prediction errors in the combined dataset. We found a significant cluster indicating that the agreement between prediction errors is reflected in the EEG signal. The upper part depicts the average regression coefficient across all electrodes, with time points within the significant cluster shadowed by the colored rectangle. The lower part shows the average regression weight for each electrode over the time course of the significant cluster.

### Supplementary Note 7 - Inclusion criteria

Participants had to answer “No” to all of these inclusion criteria to be invited to participate in the experiment.

1. Are you diagnosed with a psychiatric condition? (Major Depressive Disorder, Anxiety Disorders, etc.)
   - ☐ Yes
   - ☐ No

2. Are you diagnosed with Schizophrenia?
   - ☐ Yes
   - ☐ No

3. Are you addicted to alcohol or cannabis?
   - ☐ Yes
   - ☐ No

4. Are you diagnosed with Autism Spectrum Disorder?
   - ☐ Yes
   - ☐ No

5. Are you diagnosed with ADHD?
   - ☐ Yes
   - ☐ No

6. Are you diagnosed with dementia or mild cognitive impairment?
   - ☐ Yes
   - ☐ No

7. Did you ever experience a head injury?
   - ☐ Yes
   - ☐ No

8. Do you have difficulty distinguishing between certain colors (color vision deficiency)?
   - ☐ Yes
   - ☐ No

#### Supplementary Note 8 - Working memory task

Before arriving at the experiment, participants completed a change detection task online in which they were required to maintain and retrieve visual information under varying load conditions (*85*). On each trial, participants were shown a visual array of colored squares (set size of 4 or 8 squares). Squares in each array had distinct colors and were evenly spread across the screen. Each trial started with the presentation of the squares array (i.e., encoding phase, 200 ms), followed by a fixation cross (i.e., retention phase, 900 ms) and then a target (i.e., retrieval phase, until-response with a 6-second deadline). The target screen included one colored square randomly selected by the computer in a color that is either the 'same' or 'different' color as the square that appeared in the same location in the memorized array. Participants were asked to respond 'same' or 'different' by pressing 's' or 'k' response-keys (keyboard mapping was counterbalanced between participants). Following the target screen, participants saw feedback indicating whether their response was correct or incorrect, followed by a fixation screen (inter-trial interval, 500 ms fixation). Each participant completed 120 trials. The size of each square was 1.3° x 1.3° (all visual angles assume a 60cm distance from the participant to the screen), and the colors of the squares were randomly picked in each trial from 9 highly discriminable colors: red, magenta, blue, cyan, green, yellow, orange, brown, and black. (RGB values, respectively: 254,0,0; 255,0,254; 0,0,254; 0,255,255; 0,255,1; 255,255,0; 255,128,65; 128,64,0; 0,0,0). The squares were equally distributed around the four quadrants of the screen. Within each quadrant, one (set size 4) or two (set size 8) square locations were randomly selected by the computer out of three possible locations in every quadrant of the screen. To take into account the fact that the experiment was conducted on participants' personal computers, locations were in absolute distances compared to the center of their screen. The locations were 2.7°,5.3°, or 8° horizontally and vertically from the center of the screen, in each of the quadrants: Q1: (-2.7°,2.7°);(-5.3°,5.3°);(-8°,8°;) Q2:(2.7°,2.7°);(5.3°,5.3°);(8°,8°) Q3: (2.7°,-2.7°); (5.3°,-5.3°); (8°,-8°) Q4: (-2.7°,-2.7°);(-5.3°,-5.3°); (-8°,-8°). We did not replicate the previously reported negative association between working memory capacity and outcome-irrelevant learning (Pearson's r posterior median = -0.02, HDI95% [-0.25, 0.20], pd = 57%) (*5*, *29*). Two factors may have contributed to this discrepancy. First, the current sample was substantially smaller than those in previous experiments (N = 76 versus 174, 453, and 135), limiting the precision of the estimated association. Second, the current sample consisted exclusively of undergraduate students and showed higher mean working memory capacity and somewhat lower variability (M = 2.9, SD = 0.84) than previous online samples (M = 2.1, SD = 0.96). This more restricted range may have attenuated the observed association.
